# Bioclimatic versus multi-environmental niche modelling of the Balkan plant species *Cirsium candelabrum* Griseb. under present and future climates

**DOI:** 10.64898/2026.12.04.771512

**Authors:** Janez Kermavnar, Lado Kutnar

**Author notes:** Corresponding author (JK). JK and LK contributed to conceptualization and design, JK collected the data and completed analyses, JK contributed to the drafting of the manuscript, both authors contributed to the editing of the manuscript.

## Abstract

Understanding and predicting how plant species will respond to climate change is essential for biodiversity conservation and developing management strategies that address potential invasiveness. The species investigated in this study, *Cirsium candelabrum* Griseb. (hereafter Circan), is endemic to the Balkan Peninsula but has recently been reported to spread into non-native regions. To assess its potential distribution, species distribution modelling (SDM) was conducted using the MaxEnt algorithm under current and future climate conditions. Future projections were evaluated across three time periods and four scenarios, the modelling was performed across three spatial extents. The final models identified mean annual precipitation, mean temperature of the wettest quarter and mean annual temperature as the most influential climatic variables determining the present distribution of Circan. Among edaphic predictors, soil nitrogen content contributed substantially to model performance, while the proportion of bare land also emerged as a significant factor. Climate projections indicated that future climate change is likely to reduce the overall potential habitat suitability of the species by approximately 14% on average, although the magnitude of range size change varied considerably among climate scenarios. Two principal findings emerged from the analyses. (1) Predicted range shifts were strongly dependent on the set of environmental variables included in the modelling framework. Range contractions were consistently greater in models that incorporated both climatic and non-climatic environmental predictors compared with models based solely on bioclimatic variables. (2) Model predictions differed markedly between the native and non-native ranges of Circan. In particular, projections suggested that habitat suitability may increase in parts of Croatia and Slovenia under future climatic conditions, especially for models that included only bioclimatic predictors. These results highlight the methodological importance of integrating both static and dynamic environmental variables in SDM analyses. Furthermore, the findings suggest that Circan has the potential to become further naturalized outside its native range, with expansion likely facilitated by ongoing climate warming and habitat disturbances.

## Introduction

Species distribution models, also known as ecological niche models or habitat suitability models, have become commonplace to understand the dynamics of biodiversity distribution in space and time [1–3]. By combining data of species occurrence and environmental variables, species distribution modelling (SDM) is increasingly used among researchers for predicting potential impacts of environmental changes, particularly in the context of climate change-induced range shifts [4]. Application of SDM is nowadays facilitated by the availability of open-source spatial data on factors determining species distribution and modern machine-learning methods.

SDM results are not only helpful in delineating the presumable locations of target species but can also provide robust assessments of where species may persist or disperse to in the future [5]. Changes in habitat suitability and how it could be altered under projected climate change can be analyzed by distribution modelling. SDMs are extensively employed in biodiversity conservation research, species invasion studies and evolutionary biology [6]. This approach has been widely employed for a variety of plant species, with particular attention paid to endangered taxa with narrow distribution ranges, such as rare, threated or endemic species [7,8]. Conversely, numerous articles have sought to predict the potential habitat suitability of naturalized or invasive plant species [9–11]. Plant invasions have been recognized as an agent of global change that has the potential to have severe impacts under climate change [12,13].

Climate change is considered one of the main threats to the biodiversity of plant communities and is already affecting the current distribution pattern of plant species. Despite high variability in species responses to climate change [14], it is generally expected that climatic suitability is shifting towards higher latitudes and elevations (although opposing results exist, e.g. [5]) and many currently favorable sites will become unfavorable in the future [4]. In response to warming climate, thermophilic species are expected to increase whereas cold-adapted species may be affected negatively. Changing precipitation regimes and more frequent summer droughts in temperate regions are causing abiotic shifts in favor of more drought-tolerant species. It is anticipated that climate change facilitates plant invasions but at the same time may threaten the existence of endemic plants with specific ecological requirements. It was also concluded that species with small ranges will be especially vulnerable to future climate change, accompanied with land-use change [15].

Given the observed and projected changes in climatic conditions, it is reasonable to expect that habitats of most plant species will shift accordingly. This is because many climatic characteristics have a direct impact on their physiological performance. Nevertheless, recent studies (e.g. [5,16,17]) have demonstrated that other environmental predictors, such as soil, topography or land-use variables, should not be disregarded when modelling current and future distributions. Incorporating climatic variables alone may overestimate climate change impacts on predicting distribution of target species [18]. Since the geographic distribution of any plant species is constrained by dynamic and static environmental variables, using both types of predictors is likely to improve accuracy of the modelling and provide more realistic prediction of species distribution under the influence of climate change [19].

*Cirsium candelabrum* Griseb. (Asteraceae) is a biennial plant species with native distribution in the Balkan Peninsula [20]. This species has been mainly studied in terms of phytosociology or reports on its potential invasiveness. The observational findings so far in Slovenia, Croatia and European part of Turkey have indicated the possible start of uncontrolled spreading of *C. candelabrum* outside its natural range [21–23]. However, its potential distribution on a wider spatial scale and future changes in habitat suitability were not explored to this date. Thus far, no research has employed MaxEnt modelling algorithm to predict the suitable habitat of *C. candelabrum* in its entire range under the conditions of future climate change.

The objective of this study is to model the present and future potential distribution of *C. candelabrum* in Balkan Peninsula using open-source climatic, soil and land cover data. We aimed at comparing different climate change scenarios and time periods. Furthermore, we modelled the probability of occurrence using two different sets of environmental predictors (all = bioclimatic + soil + land cover versus bioclimatic only) and three geographic extents: whole study area (11 Balkan countries), native range (nine countries) and non-native range (Slovenia and Croatia). The MaxEnt algorithm was used to forecast the potential habitat suitability under current and future climate change scenarios, combining four different Shared Socio-economic Pathways (i.e. SSP 1-2.6, SSP2-4.5, SSP3-7.0, SSP5-8.5) and three time periods (i.e. 2020-2040, 2040-2060, 2060-2080).

## Methods

### Target species description

*Cirsium candelabrum* Griseb. (Asteraceae) is a biennial plant that develops a rosette of basal leaves in the first year and a tall (from 150 to 300 cm) stem in the following year [23]. It can be easily distinguished from other *Cirsium* species as it is characterized by peculiar habitus with spiny leaves and stem greatly branched nearly from base to synflorescence and branches pendulous due to the weight of flowering capitula in clusters [21,23]. Each individual produces a large number of tiny achenes with pappus of plumose setae that can be easily dispersed by wind or vehicles on locations significantly far from mother plants.

The natural range comprises the territory of the Balkans: Bosnia and Herzegovina, Montenegro, Albania, Serbia, Kosovo, Macedonia, Greece, Bulgaria and south-west Romania. It is considered as a Balkan endemic plant [24,25]. Outside of its native range, *C. candelabrum* has been so far reported in Slovenia [22], Croatia [26] and in the European part of Turkey [21]. In these areas, it is spreading as naturalized invasive species in a wide variety of habitats (e.g. embankments along roads, building plots, scrubs, stony places) due to the efficient modes of long-distance seed dispersal. *C. candelabrum* is a disturbance-dependent taxon. Road construction, building areas with waste material and other forms of anthropogenic impacts create suitable habitats for the immigration of this ruderal species [25]. *C. candelabrum* prefers sunny and dry areas, especially on skeletal, sand or stony soils. It is also characteristic species of mountain roads in Greece and North Macedonia, generally at 800–1700 m a.s.l., occasionally even at higher altitudes [23,24].

In Slovenia and Croatia, *C. candelabrum* was found to occur in anthropogenic habitats along roads, especially when the natural vegetation has been removed by means of road building or reconstruction. Recently, its spread in natural forests has been noted, especially in larger canopy gaps with disturbed soils and along forest edges and roads [26] (Fig 1).

**Fig 1.**
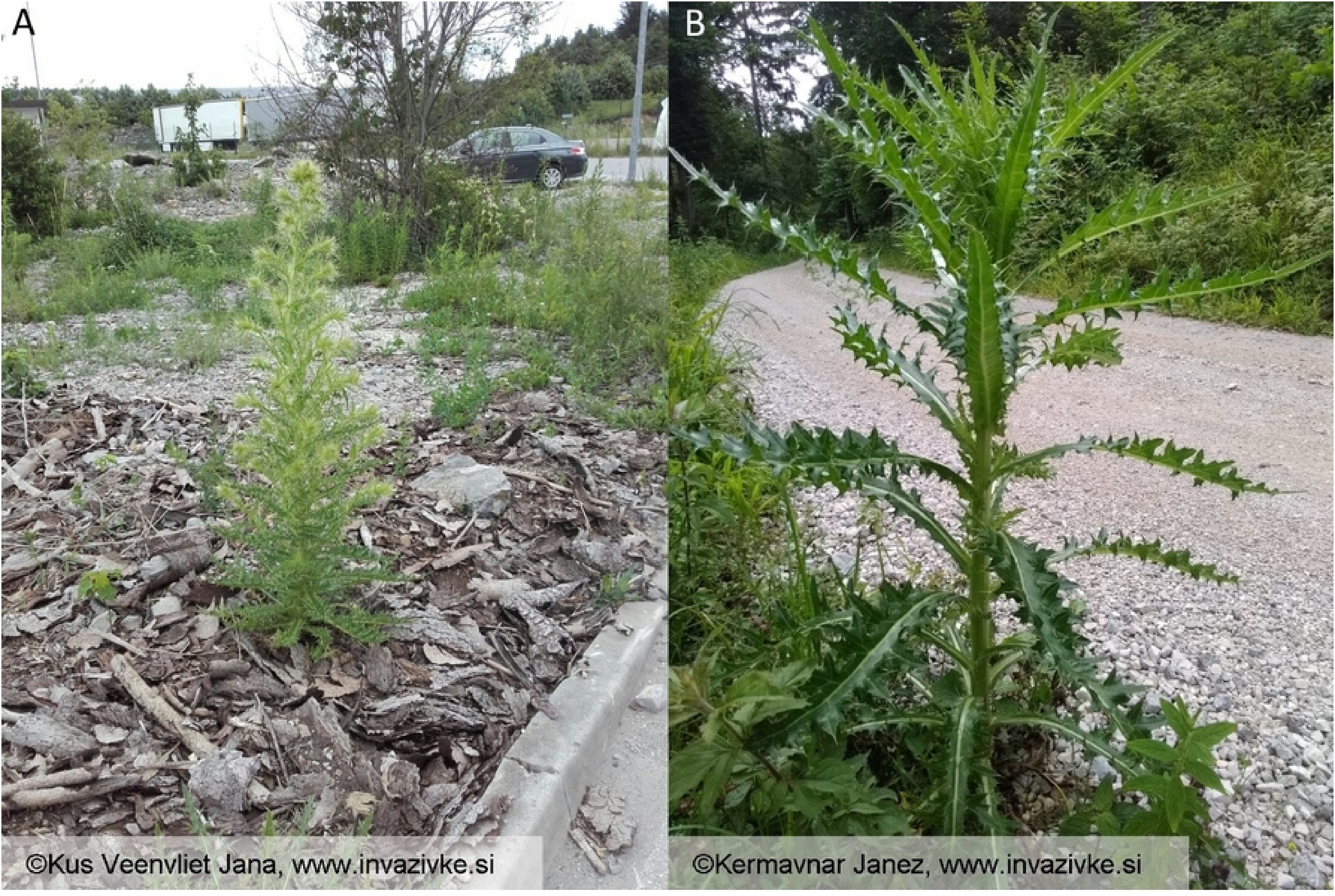
*Cirsium candelabrum* in different habitats. a) Mature individual of *C. candelabrum* in a ruderal habitat in industrial zone where it was first detected in Slovenia. The photo was taken in 2017. b) Young *C. candelabrum* plant growing along forest road in remote mountain area, Dinaric region of Slovenia. The photo was taken in 2020. Source: www.invazivke.si

### Study area

The study area of this study includes 11 countries in the Balkan Peninsula (listed in alphabetic order): Albania, Bosnia and Herzegovina, Bulgaria, Croatia, Greece, Kosovo, Macedonia, Montenegro, Romania, Serbia and Slovenia. *C. candelabrum* is native to all these Balkan countries except for Croatia and Slovenia where its invasive spreading has been observed in the last two decades. The spatial extent of study area is from 34.80°N to 48.27°N and from 13.38°E to 29.72°E.

Three different geographic extents were used in modelling: whole study area (11 countries), native range of *C. candelabrum* (nine countries) and its non-native range (Slovenia and Croatia). Its spread has been reported in Turkey as well. However, European part of Turkey was not included in our analysis because no georeferenced data for the occurrence of *C. candelabrum* were available.

### Data collection and processing

#### Occurrence data

Occurrence records of *C. candelabrum* were gathered from different databases and literature sources. We have used available records from Global Biodiversity Information Facility (GBIF, 158 in total; https://www.gbif.org/) and iNaturalist (31; https://www.inaturalist.org/). For Slovenia, 92 occurrence records were obtained from Sistem Invazivke database [27]. For Croatia, we used 50 occurrence points reported by Milović et al. [23] and 38 georeferenced records published in Borovečki-Voska et al. [26]. For Northern Macedonia, recent report on one record from Haziri [24] was used. A total of 370 occurrence records were collected.

We then performed cleaning and filtering of occurrence records. The CoordinateCleaner package [28] was used to omit the records out of the study area, duplicates and minor number of records with erroneous coordinates (e.g. located in the sea). With this step, we altogether omitted 28 records. Remaining 342 geolocated records were subjected to thinning procedure due to spatial autocorrelation. The problem of geographically uneven sampling effort is frequent in species distribution data and influences the quality of modelling (risk of model overfitting) by inflating model accuracy [29–31]. We reduced the spatial autocorrelation of cleaned occurrence data by rasterizing the study area and down-sampling to one occurrence record per raster grid cell (pixel) to match the resolution of the environmental data. A grid of 30 × 30 arc-seconds (∼1 × 1 km) cell size covering the entire land surface within the study area was adopted, and one occurrence record closest to each grid’s center was kept while the remaining points were deleted. Spatial thinning of species occurrence records was performed using QGIS version 3.20.2 (https://qgis.org/). After spatial thinning, the total number of occurrence records was reduced to a total of 160 geolocated points (Fig 2). This filtered dataset was then used in species distribution modelling.

**Fig 2.**
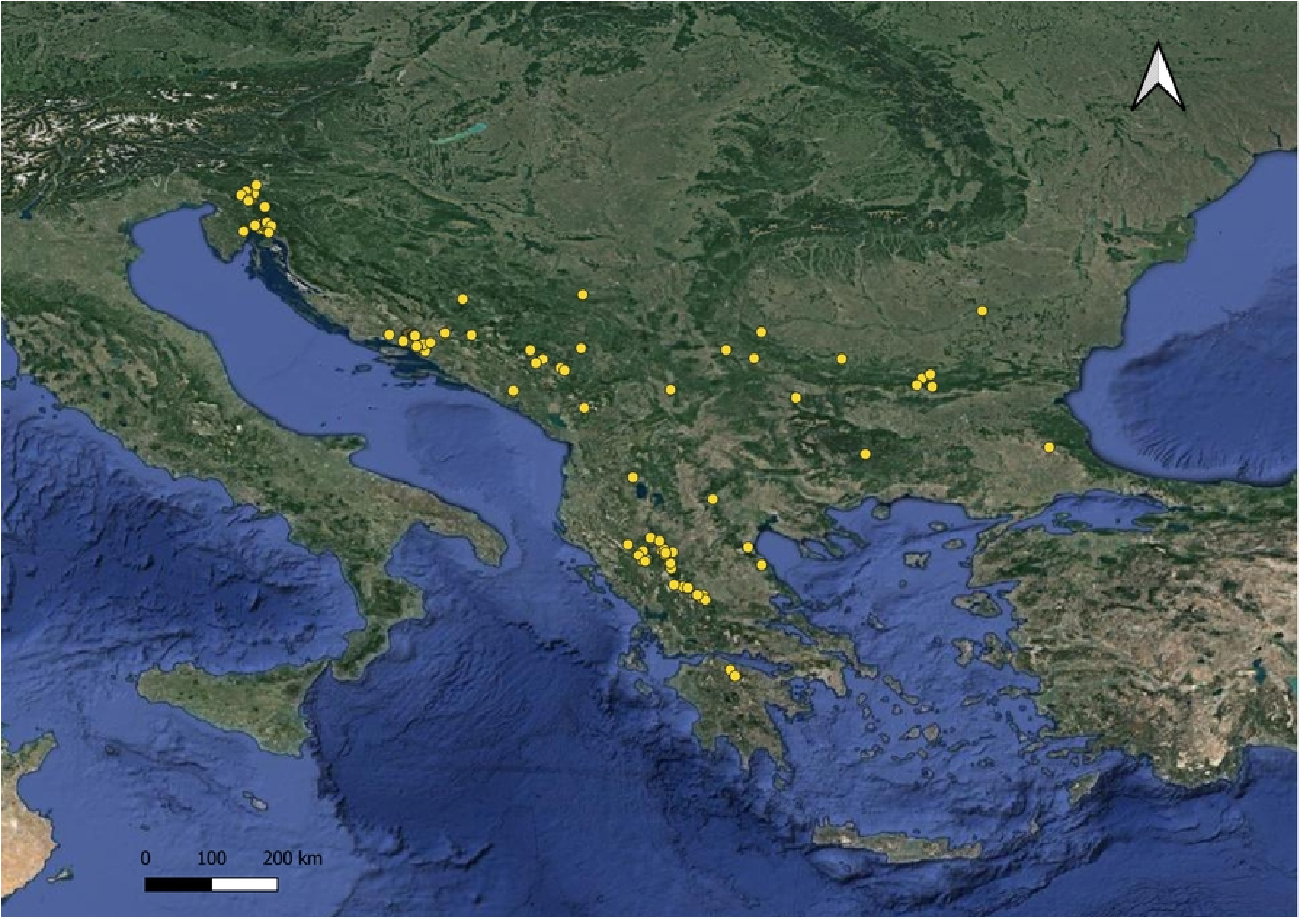
Occurrence records used for modelling the habitat suitability of *Cirsium candelabrum*. The map shows a total of 160 georeferenced localities across the Balkan Peninsula. Map created with QGIS software.

#### Environmental variables

The choice of predictive variables for SDM was based on two considerations: i) their relevance as ecologically meaningful factors driving the distribution of studied species, and ii) the availability of respective open data in the form of global spatial layers.

The open-source data for gridded bioclimatic, soil and land cover variables were used. Climatic parameters were sourced from WorldClim 2.1 database (www.worldclim.org) [32]. Soil variables were sourced from SoilGrids 2.0 database (https://soilgrids.org/) [33] and land-cover data derived from ESA WorldCover dataset (https://esa-worldcover.org/en) [34]. The data for environmental variables were downloaded at 30 arc-seconds (equivalent to approximately 1 km^2^) spatial resolution using geodata package [35]. For 160 occurrence records, we extracted all available environmental variables (19 from the WorldClim, 11 from the SoilGrids and 11 from the WorldCover), which are reported in S1 Table while the final dataset is available in the digital repository [36].

Given that many variables were spatially correlated and this could cause the over-fitting of the model prediction, these were checked for multicollinearity issue [37]. Based on pairwise correlation analysis, we excluded highly correlated variables (threshold value of ±0.7 for the Pearson’s correlation coefficient). Sequential processing resulted in the selection of 10 predictors (5 bioclimatic, 3 soil and 2 land cover variables): annual mean temperature (bio1), isothermality (bio3), mean temperature of the wettest quarter (bio8), annual precipitation (bio12), precipitation seasonality (bio15), soil pH, total nitrogen content (g/kg), soil clay content (%) and two variables associated with land cover, i.e. categories “trees” (proxy for tree/forest cover) and “bare” (proxy for areas with little to no plant cover). For soil variables, among six standard depth intervals available, 0-5 cm, 5-15 cm and 15-30 cm intervals were chosen as the most appropriate and then averaged. Selected climatic, edaphic and land cover variables were used as predictors in species distribution modelling. Their summary statistics based on used occurrence points are presented in S2 Table.

We used downscaled and calibrated CMIP6 climate gridded data for projected future climates [35] with 30 arcsec resolution based on three different general circulation models with minimal interdependency (i.e. HadGEM2-ES, MPI-ESM-LR and MIROC5), developed in the sixth Assessment Report of the Intergovernmental Panel on Climate Change (IPCC6). Raster files were stacked and then formatted according to the species dataset. Variables were derived from the latest Shared Socioeconomic Pathways (SSPs) to reflect various greenhouse gas emission scenarios. These scenarios encompass the most optimistic one SSP1-2.6 (low forcing), then two transitional SSP2-4.5 (moderate forcing) and SSP3-7.0 (moderate to high forcing) and the most pessimistic one SSP5-8.5 (high forcing). The climate data for the time frames of 2021-2040, 2041-2060 and 2061-2080 were used to project the future potential distribution of the target species. The set of different climatic variables that were used to model the current distribution were also implemented for predictions addressing future distribution.

### Species distribution modelling

We used Maximum Entropy (MaxEnt) algorithm [38], one of the most popular and globally accepted correlative modelling technique currently in use for predicting the potential distribution of species [30,39] and biological communities [40]. MaxEnt is a powerful SDM method and employs a two-step process for projecting the spatial distributions of species. First, it uses presence-only occurrence data to model species’ ecological niches. Second, it uses a set of constraints (environmental predictors) and randomly drawn background samples across the defined geographic area to identify the species’ potential distribution [41]. Robust and reliable predictions can be achieved even with a limited number of presence records [42].

We used the ‘biomod2’ package [43,44] to build the SDMs. In general, modelling framework consisted of three main steps: i) data formatting, ii) model computation and iii) projection of models. We mainly followed the procedure presented in Guisan et al. [45] and setups given in the package description. Cross-validation was employed with 10 replicates as we had relatively small sample size. For evaluation purposes, the distribution data of *C. candelabrum* were repeatedly divided into two subsets. One subset, comprising 75% of all distribution data, was used to train the model, while the remaining 25% of the data was used to evaluate the model’s performance (test data). The area under the receiving operator characteristic curve (AUC), True Skill Statistic (TSS) and Cohen’s Kappa were utilized as commonly employed evaluation metrics to assess the model’s accuracy [9,46,47]. As a rule, the accuracy of the SDMs improves with an increase in these three values. Pseudo-absence points were randomly sampled from the geographical scope of the whole study area to build models with equally balanced presence and absence coordinate points.

We modelled current and future distributions based on using i) all 10 predictors and ii) only 5 bioclimatic predictors. This fits well within recent recommendations that the optimal performance of the SDM is reached using approximately 10 variables [48]. With this we aimed at testing how the soil and land cover variables can modulate predictions. While climate data were used as dynamic variables, selected soil and land cover predictors were introduced as static variables. The models were tested in three geographic (spatial) extents: whole study area (Balkan), native range and non-native range (Slovenia and Croatia) of *C. candelabrum*. For future projections, a full factorial combination of four Shared Socioeconomic Pathways (SSPs) and three time periods (2021-2040, 2041-2060, 2061-2080) were employed (n = 12 total combinations). A composite prediction map for future climate scenarios was built by taking the mean of the suitability scores for each future climate projection for a given time period and SSP.

BIOMOD_Range Size function from the biomod2 package was used in order to quantify and present the range change over future climatic scenarios. This function produces two outputs: a table containing summary statistics of species range change and a spatial map that summarizes where species will gain or lose suitable conditions. More specifically, from both the output types, we can get information for various absolute metrics namely “Loss” which represents the number of pixels predicted to be lost by the studied species under climate change; “Absent” representing the number of pixels currently not occupied by the studied species and also not predicted to be suitable under a particular climatic scenario; “Stable” denotes the number of pixels currently occupied by the studied species and also predicted to remain occupied into the future, “Gain” represents the number of pixels which are currently not occupied by the studied species but predicted to be occupied into the future. Finally, from these four metrics, three additional relative metrics were obtained that include “Percentage loss” which corresponds to the percentage of currently occupied sites to be lost and calculated as (Loss/(Loss + Stable); “Percentage gain” corresponding to the percentage of new sites considering the species’ current distribution size and calculated as (Gain/(Loss + Stable) and “Range change” which represents the overall projection outcome and is equal to percentage gain minus percentage loss.

The relative variable importance was computed for each model as introduced by the biomod2 package. The consecutive steps of data preparation, model fitting, and model projections are summarized in S3 File. Data handling, analysis and modelling was performed in R version 4.5.3 [49].

## Results

### Variable importance and model evaluation

Our dataset showed that *C. candelabrum* occurred in a wide range of environmental conditions (Appendix 3). The most important environmental variables were three bioclimatic predictors: annual precipitation (average relative contribution of 44.4%), mean temperature of wettest quarter (29.7%) and mean annual temperature (15.2%). These were followed by bare ground land cover (13.2%) and soil nitrogen content (10.3%). Other variables (soil pH, trees land cover, isothermality, precipitation seasonality and soil clay content) had average relative importance below 5% (Fig 3).

**Fig 3.**
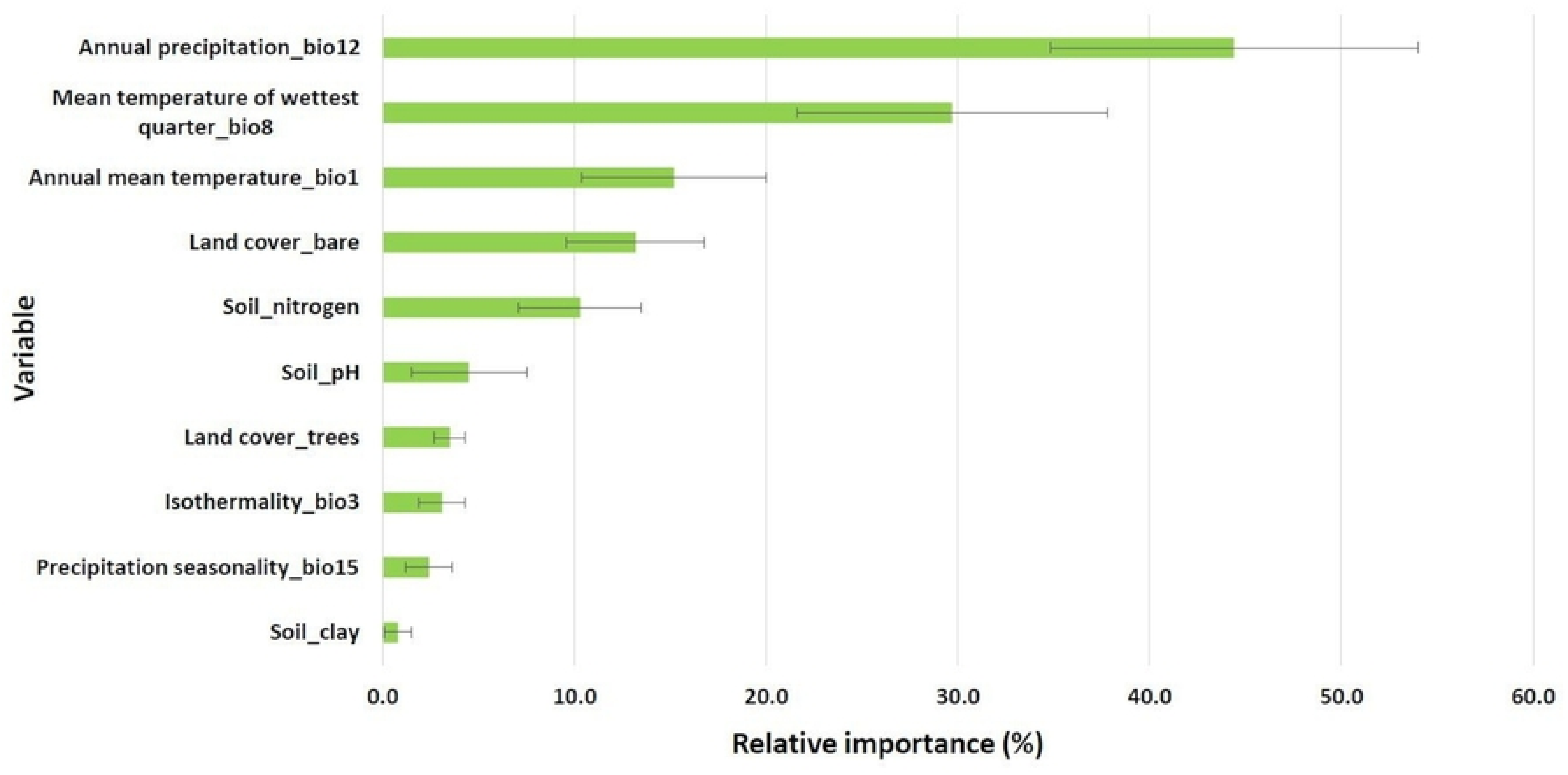
The relative importance of environmental variables. It is expressed as an average % across models for ten predictors which were selected for modelling the distribution of *Cirsium candelabrum* in Balkan Peninsula. Variables are sorted according to the mean relative importance, for definitions see S1 Table.

Average (± stand. deviation) values for AUC, TSS and Kappa statistics of the SDMs with all environmental predictors were 0.97 ± 0.03, 0.85 ± 0.06 and 0.77 ± 0.11, respectively. Corresponding values for models with bioclimatic models only were 0.92 ± 0.05, 0.76 ± 0.07 and 0.73 ± 0.09.

### Habitat suitability with all environmental predictors

Under current climatic conditions, the models with all 10 selected environmental variables (5 bioclimatic, 3 soil, 2 land cover) showed that the most western part of study region, stretching from north to south, exhibited the highest level of habitat suitability for *C. candelabrum* (Fig 4). The eastern, more continental part proved to be much less suitable area for the growth of *C. candelabrum*. Future climate change scenarios predicted that there will be a significant decrease in habitat suitability, and this plant species will show a significant contraction in its possible suitable habitats. In general, the most northwestern part of Balkan Peninsula is predicted to maintain relatively high level of habitat suitability. Moving towards south, the areas predicted to be lost evidently increased (Fig 5a). Conversely, the number of pixels (grid cells) that are predicted to be occupied under future climate scenarios but currently not occupied by the target species was minimal.

**Fig 4.**
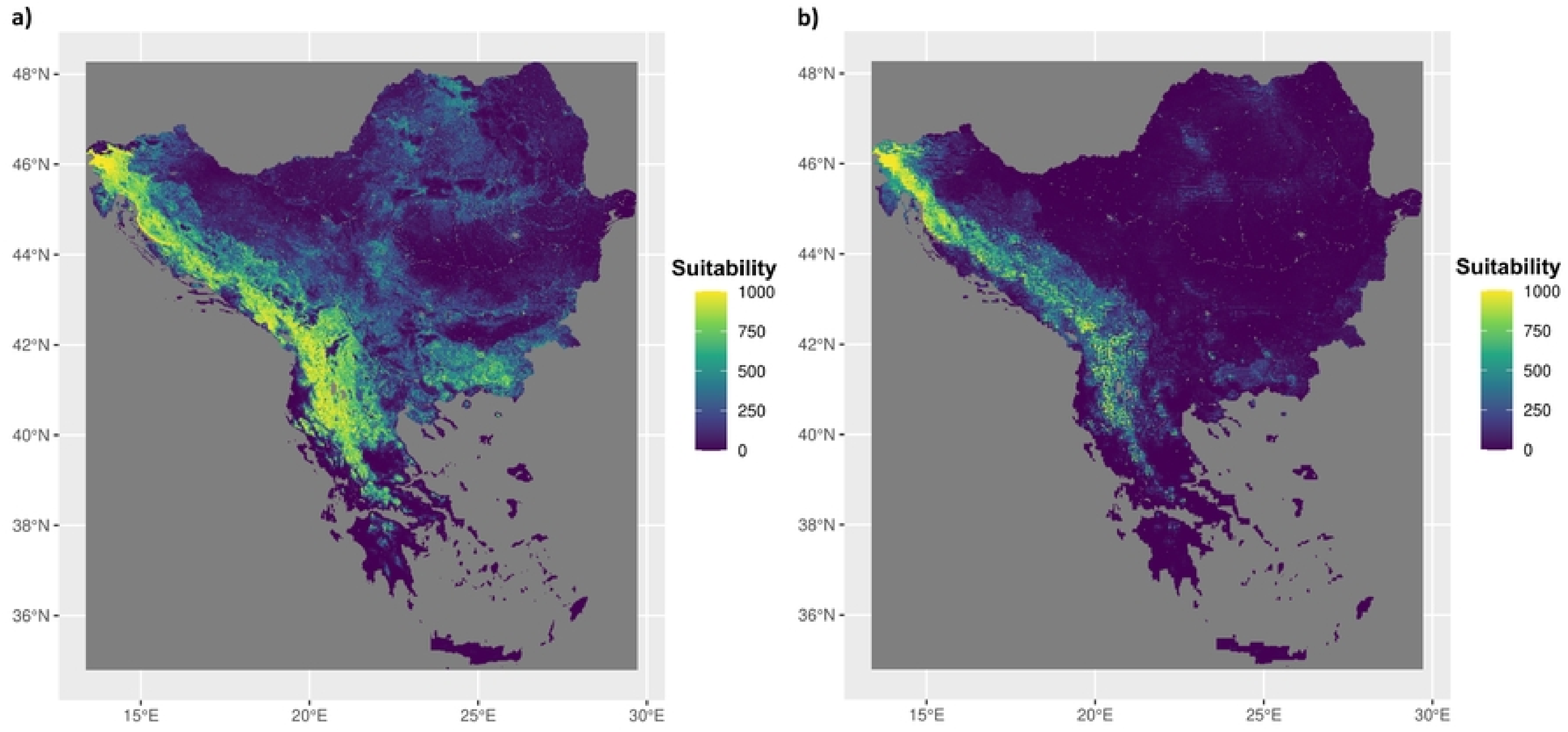
Occurrence probability based on 10 environmental predictors (5x climate, 3x soil, 2x land cover). Maps show the predicted habitat suitability of *Cirsium candelabrum* in Balkan countries: a) current and b) future distribution for scenario SSP5-8.5 and period 2061-2080. The latter was selected to represent changes with regard to the most pessimistic, far-reaching scenario.

**Fig 5.**
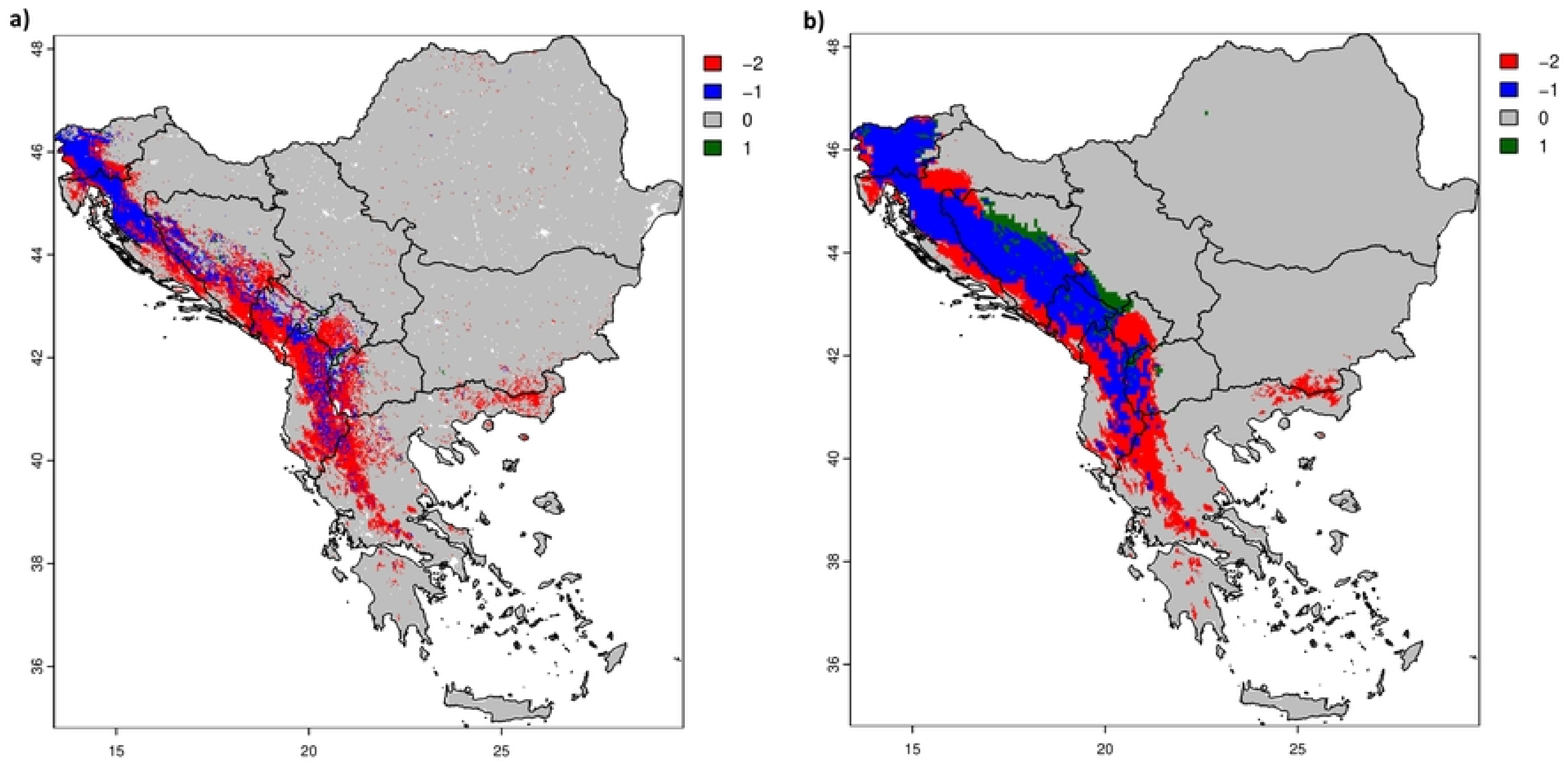
Maps of changes in habitat suitability. Summarized results for scenario SSP5-8.5 and period 2061-2080 are presented. a) The map shows changes based on models with all environmental predictors. b) The map shows changes based on models with climatic predictors only. In both maps, the legend reads as:-2 (red) = pixels predicted to be lost,-1 (blue) = predicted to remain occupied, 0 (grey) = predicted to remain unoccupied, 1 (green) = predicted to be gained.

### Habitat suitability with bioclimatic predictors only

Compared to the models with all environmental predictors, the models including only 5 bioclimatic variables generally showed larger area where studied species is predicted to occur (Fig 6). In terms of geographic distribution, similar patterns can be recognized, i.e. majority of continental parts of the Balkan Peninsula are almost unsuitable for *C. candelabrum*. Under the future scenario SSP5-8.5 and period 2061-2080, the habitat suitability (or climatic suitability in that case) was predicted to decrease but with lower range size reduction compared to the models with all predictors. Areas with high suitability will remain along northwest-southeast direction in the western part of study area. The area with greatest concentration of pixels where suitability is predicted to be lost, was in the southern part (e.g. Greece) but also some other places along the Adriatic coast. Conversely, some smaller areas in Bosnia and Herzegovina and in Serbia were predicted to gain in suitability for *C. candelabrum* (Fig 5b).

**Fig 6.**
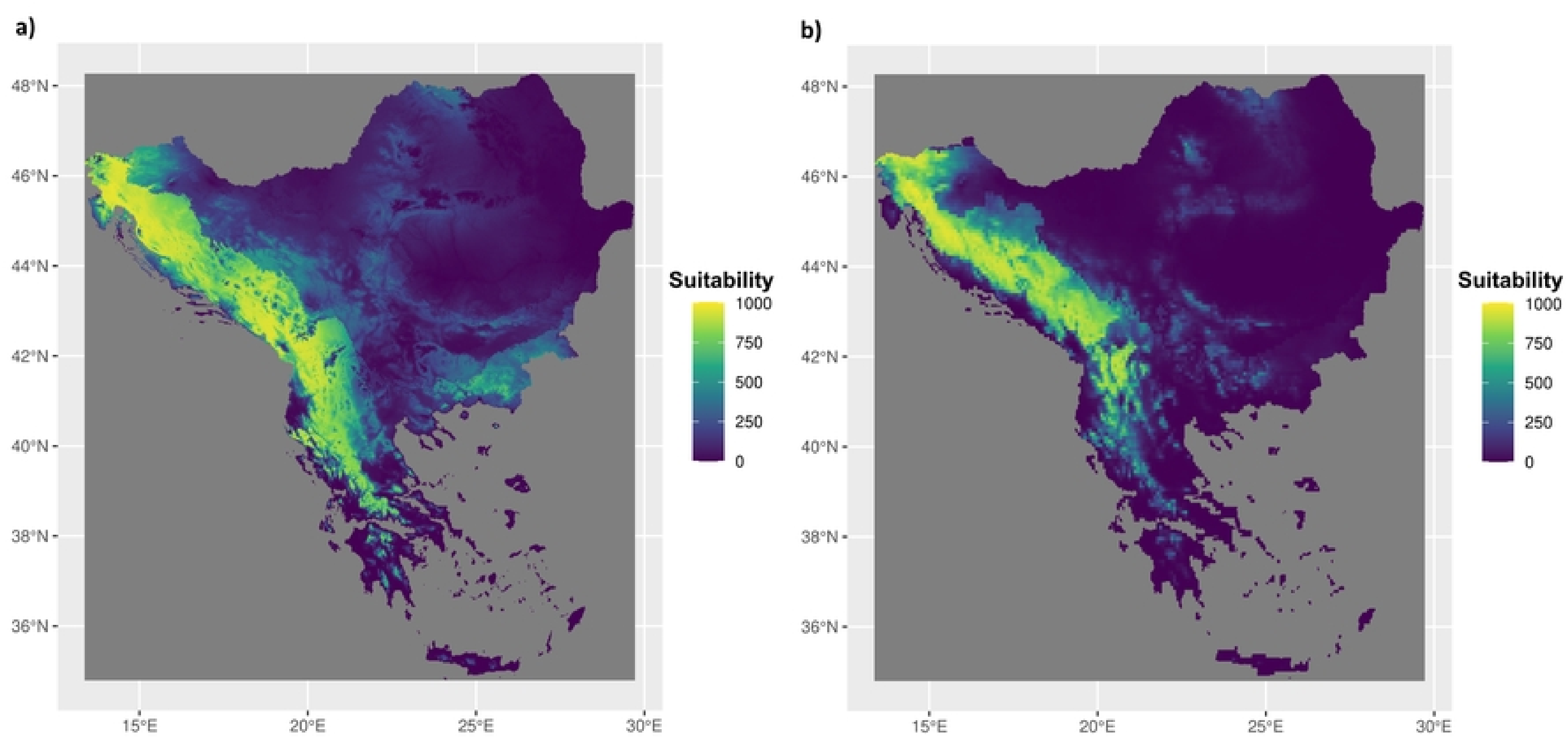
Occurrence probability based on five climatic predictors. Maps show the predicted habitat suitability of *Cirsium candelabrum* in Balkan countries: a) current and b) future distribution for scenario SSP5-8.5 and period 2061-2080. The latter was selected to represent changes with regard to the most pessimistic, far-reaching scenario.

### Range size changes

For the whole study area (Balkan Peninsula) and for all 12 combinations, changes in range size were consistently more negative for SDMs with all environmental predictors compared to models with bioclimatic variables only (Fig 7). For SDMs with all environmental predictors, the average range size change across all combinations was-45.5%, ranging from-69.0% (SSP3-7.0, 2061-2080) to-27.0% (SSP1-2.6, 2041-2060). For models with only bioclimatic predictors, the average range size change across all combinations was-10.0%, ranging from-34.7% (SSP5-8.5, 2061-2080) to 15.3% (SSP1-2.6, 2041-2060).

**Fig 7.**
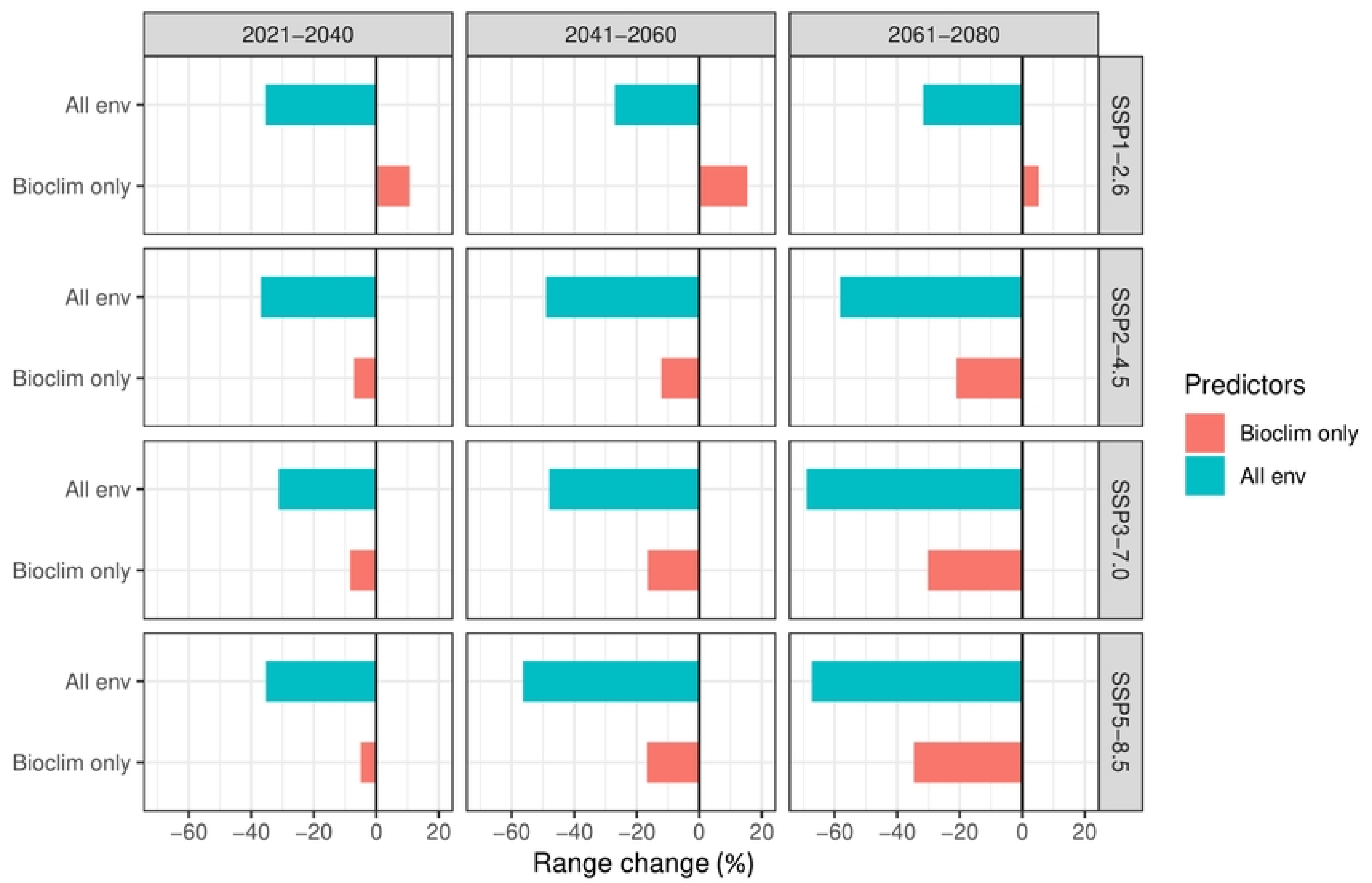
Mean range size change for 12 different combinations of four SSPs (rows) and three time periods (columns). The range size change is expressed in % as a difference between current and future projections. Separate results for SDMs with all environmental predictors (green bars) and for models with bioclimatic predictors only (red bars) are shown. Negative range change means range contraction whereas positive range change indicates range expansion.

The analysis for two geographic extents, i.e. native (nine countries) and non-native (Slovenia and Croatia), showed evident differences in range size changes (Fig 8). For native spatial extent and SDMs with all environmental predictors, the average range size change across all combinations was-30.0%, ranging from-65.4% (SSP5-8.5, 2061-2080) to 0.9% (SSP2-4.5, 2021-2040). For non-native spatial extent and SDMs with all environmental predictors, the average range size change across all combinations was-15.4%, ranging from-48.4% (SSP2-4.5, 2061-2080) to 18.1% (SSP1-2.6, 2041-2060). For native spatial extent and models with bioclimatic predictors only, the average range size change across all combinations was-27.1%, ranging from-48.8% (SSP3-7.0, 2041-2060) to-6.1% (SSP2-4.5, 2021-2040). Finally, for non-native spatial extent and models with bioclimatic predictors only, the average range size change across all combinations was 17.0%, ranging from-1.1% (SSP2-4.5, 2021-2040) to 36.7% (SSP5-8.5, 2021-2040; Fig 8).

**Fig 8.**
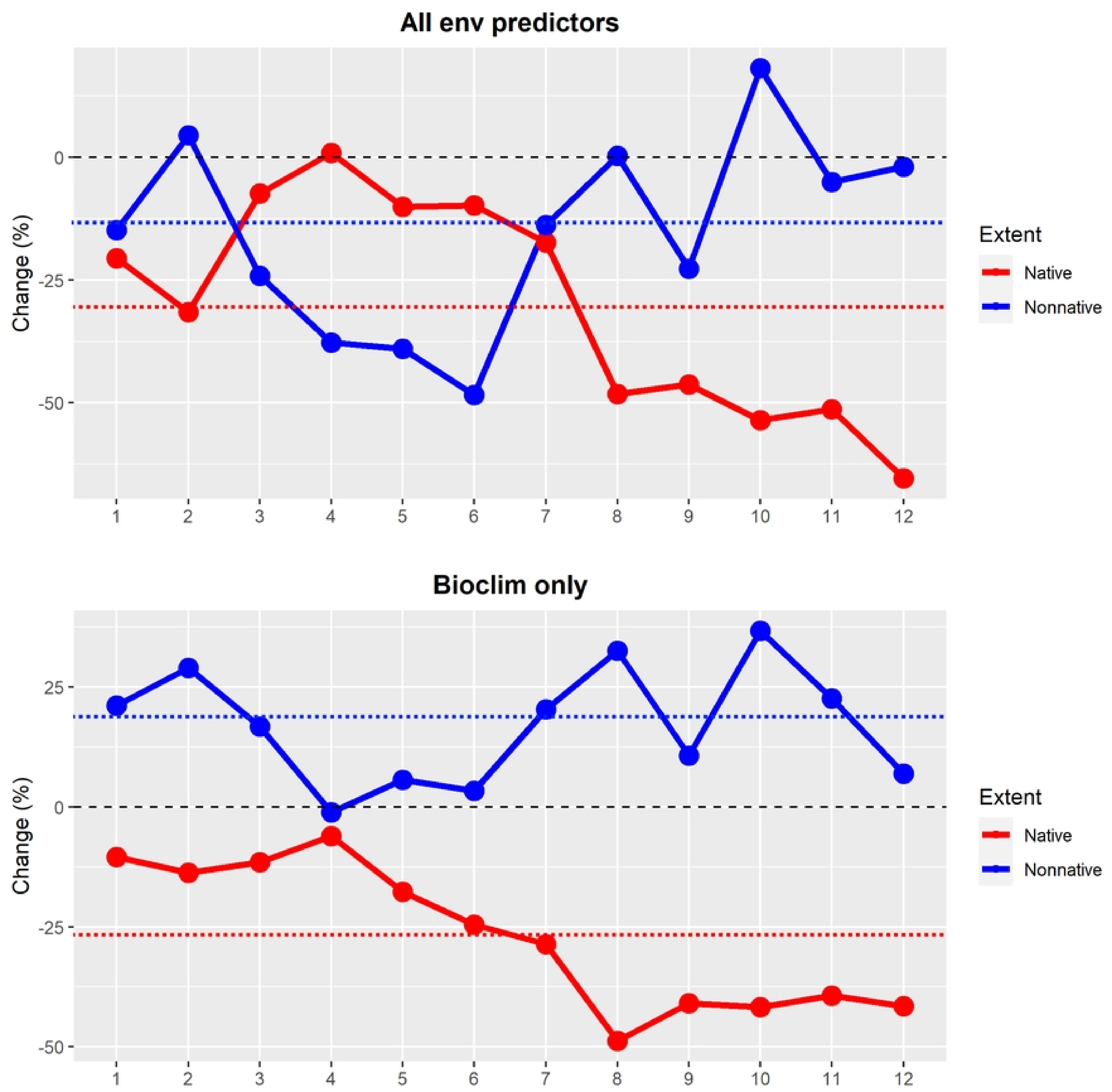
Mean range size change for two geographic extents: native (nine countries) and non-native (Slovenia and Croatia). The range size change is expressed in % as a difference between current and future projections, with dashed black line at 0 denoting no change. The upper panel shows results for SDMs with all environmental predictors while the lower panel is for models with bioclimatic predictors only. Dotted, colored horizontal lines display average values across all combinations. Upper panel: -15.4% (blue) for non-native and -30.0% (red) for native extent. Lower panel: 17.0% (blue) for non-native and -27.1% (red) for native extent The combinations of SSPs and future time periods (on the X axis) are coded as follows: 1 = SSP1-2.6 & 2021-2040, 2 = SSP1-2.6 & 2041-2060, 3 = SSP1-2.6 & 2061-2080, 4 = SSP2-4.5 & 2021-2040, 5 = SSP2-4.5 & 2041-2060, 6 = SSP2-4.5 & 2061-2080, 7 = SSP3-7.0 & 2021-2040, 8 = SSP3-7.0 & 2041-2060, 9 = SSP3-7.0 & 2061-2080, 10 = SSP5-8.5 & 2021-2040, 11 = SSP5-8.5 & 2041-2060, 12 = SSP5-8.5 & 2061-2080.

## Discussion

The main motivation behind this study was the lack of proper data-based information for distribution pattern and potential shifts in future habitat suitability of *Cirsium candelabrum* Griseb. (hereafter Circan), an endemic plant species native to larger part of the Balkan Peninsula. An initial task was to gather all available data on occurrence records of Circan across Balkans. With species distribution models built based on MaxEnt algorithm, to our knowledge, this is the first study to perform quantification of potential climate change effects on species geographic distribution, complementing previous research for other taxonomic groups in this particular region (e.g. [50]). Results showed that the future suitable area for Circan exhibit contraction compared to the current area in all climate scenarios, except for slightly positive range size change in case of SSP1-2.6. In addition to different scenarios and time periods, our study implements various modelling options depending on what type of predictors were included in SDMs and for what spatial extent (native vs. non-native range).

### Drivers of current distribution patterns

The current distribution of Circan is primarily shaped by a combination of bioclimatic, soil, and land cover variables. Out of 34 considered environmental factors, which were utilized in the preliminary analysis, 10 variables including annual precipitation, mean temperature of wettest quarter, mean annual temperature, cover of bare ground, soil nitrogen, soil pH, cover of trees, isothermality, precipitation seasonality and soil clay content (in order of importance) were not strongly correlated and appeared as the leading predictors and were thus used in constructing SDMs. These variables align with the species’ preference for Mediterranean-influenced climates in the Balkan Peninsula, where cold northern air masses and warm southern influences create significant temperature and precipitation gradients. This result is consistent with previous studies showing that large-scale climatic gradients play a primary role in determining the geographic distribution of herbaceous plant species [4], particularly in the Mediterranean and Balkan regions where precipitation seasonality and temperature extremes strongly constrain plant performance. This aligns with the broader understanding of Balkan endemics, which are often restricted by specific hygric and thermal envelopes [51]. The strong contribution of temperature variables further indicates that Circan occupies a relatively broad climatic niche defined by both thermal conditions and moisture regimes. The importance of precipitation-related variables suggests that water availability, especially during biologically active periods, is a key factor governing the establishment and persistence of Circan populations. Studied species can locally grow on relatively dry, stony sites [25]. However, as many Mediterranean and Balkan regions are expected to experience increased aridity, the future persistence of Circan in its native range may be constrained by reduced water availability during critical life-history stages.

Beyond climate, edaphic and land-cover variables also played a non-negligible role in determining habitat suitability. Soil nitrogen content emerged as the most influential soil predictor, likely facilitating Circan’s establishment in nutrient-enriched sites. This edaphic requirement suggests that Circan possesses more or less nitrophilous character, common among opportunistic ruderal colonizers. This finding is ecologically plausible given that many *Cirsium* species with short life cycles are known to respond positively to disturbed habitats [52] and exhibit adaptability to drier conditions. The contribution of bare land cover further supports the association of Circan with open, anthropogenically altered environments such as roadsides, scrubs and abandoned grasslands. While climate sets the broad distributional limits of the species, local habitat conditions related to soil fertility and disturbance can substantially modify habitat suitability within climatically favorable areas [53]. Together, these findings emphasize that the current native distribution of Circan is shaped by a combination of climatic factors acting across different temporal scales, reinforcing the notion that multi-variable frameworks are essential for accurately modelling plant species distributions.

### Predictions are dependent on variables included in the modelling

Model projections under future climate scenarios indicated a substantial reduction in potential habitat suitability for Circan, averaging -13.9% across different SSP scenarios and time periods. The exception were SDMs with bioclimatic predictors only, for which range expansion of ∼10% was predicted for the most optimistic scenario SSP1-2.6. Such variability among scenarios is expected, given the uncertainty associated with future greenhouse gas emissions and climate trajectories. The general tendency toward range contraction suggests that changes in temperature and precipitation regimes may exceed the climatic tolerances of the species in parts of its current range. The projected decrease is likely linked to increased temperatures and altered precipitation patterns, despite Circan’s tolerance for summer drought. Nevertheless, SDM predictions of future species distributions as a response to climate change must be treated with caution [54,55].

A key insight from our study is the dependency of predicted range shifts on the environmental variables incorporated into the models, i.e. predictions of future distribution were highly sensitive to the choice of predictors. Models that incorporated both bioclimatic and non-climatic variables consistently predicted stronger range size contractions than models based solely on bioclimatic predictors. The predicted range size contraction was on average more than three-fold higher for SDMs with all environmental predictors compared to models with bioclimatic variables only. Evaluation scores of SDMs (accuracy criteria and overall predictive ability) were better if bioclimatic variables were complemented with soil and land-use predictors hence integrating non-climatic information yielded more robust predictions. This suggests that climate-only models may be overly optimistic about a species’ ability to migrate. In case of Circan, while the climate may become suitable in new areas, the lack of specific edaphic conditions or the presence of dense vegetation (limiting bare land availability) may act as a barrier to actual establishment.

This discrepancy underscores the risk of overestimating the availability of suitable habitats when relying exclusively on bioclimatic variables [56], which often overlook local-scale constraints to plant establishment and persistence [19]. Comparative studies have shown that incorporating soil data enhances model performance and results in improved predictive accuracy [57]. Similarly, land-use and disturbance proxies can equal or even surpass the predictive power of climate or topography, particularly for taxa in heterogeneous landscapes [58–60]. By ignoring these static (in terms of modelling) variables, bioclimatic envelopes often overpredict habitat suitability owing to the absence of favorable substrate conditions [61,62]. Consequently, a multi-variable framework – integrating dynamic climate data with static soil and land-use information – is essential for producing more realistic predictions of species distribution under climate change and achieving higher biological realism.

### Changes in range size differ between geographic extents

Another important result from our study is the contrasting response of Circan between its native and non-native ranges. While habitat suitability is generally expected to decrease within the native Balkan range, projections for parts of the non-native range, particularly Slovenia and Croatia, indicate an increase in future suitability under several scenarios, especially when only bioclimatic predictors were considered. Range size contraction can be attributed to warming temperatures and altered precipitation regimes that could exacerbate habitat loss. On the other hand, observed pattern suggests that climate change may create new opportunities for the species outside its native distribution, potentially facilitating further spread and naturalization.

The increase in predicted suitability in the non-native range may reflect a combination of climatic alterations and the availability of disturbed habitats that favor Circan’s establishment. Many neophytes capitalize on degradation of semi-natural habitats such as temperate managed forests [63]. Regions such as Slovenia and Croatia may experience climatic conditions that become increasingly similar to those currently occupied by Circan its native range, while also offering abundant anthropogenic habitats with higher resource availability. These findings align with broader evidence that climate change can enhance the invasion potential of some plant species by expanding climatically suitable areas beyond their historical ranges [64,65].

The projected expansion in these regions, particularly under bioclimatic-only models, suggests that Circan may track its thermal envelope northward, a classic hallmark of potential invasiveness [66]. However, the discrepancy between models with different predictor sets also highlights the importance of cautious interpretation. When static variables were included, the projected increase in suitability in the non-native range was less pronounced, indicating that local habitat constraints may limit actual spread. This reinforces the idea that climate suitability alone does not guarantee successful establishment and that interactions between climate, soil, and disturbance regimes ultimately determine invasion outcomes [67].

### Methodological, management and conservation implications

This study underscores the importance of incorporating both dynamic (climatic) and static (edaphic and land-cover) predictors in species distribution modelling, particularly when projecting future distributions under climate change [68]. Our results clearly demonstrate that the inclusion of non-climatic variables can substantially alter predicted range shifts, often leading to more conservative and potentially more realistic projections. Ignoring such variables may result in overestimation of future suitable areas, especially for species with specific habitat requirements or strong associations with disturbed environments.

The use of multiple spatial extents further strengthens our findings by addressing potential biases related to background selection and spatial scale. Differences in model outcomes across extents highlight the sensitivity of SDMs to methodological choices and emphasize the need for transparent and carefully justified modelling frameworks. By comparing models across predictor sets, spatial extents, and climate scenarios, this study provides a more nuanced understanding of uncertainty in SDM projections and contributes to best-practice recommendations for future modelling efforts.

From a management perspective, our findings suggest that Circan may face increased pressure in parts of its native range due to climate change, potentially warranting monitoring and conservation attention, particularly in climatically marginal populations. At the same time, the projected increase in suitability in parts of the non-native range raises concerns about further spread and naturalization, especially in disturbed habitats that are likely to increase under ongoing climate and land-use change.

Given the species’ affinity for nutrient-rich and disturbed environments, management strategies aimed at reducing disturbance could help mitigate its expansion in non-native regions. Early detection and monitoring efforts in areas predicted to become more suitable under future climates may be particularly effective in preventing establishment and spread. Overall, this study highlights the dual challenge of conserving endemic species within their native ranges while simultaneously managing their potential invasiveness elsewhere [65].

### Study limitations

Several shortcomings may have influenced the performance and interpretation of our species distribution models and the resulting estimates of range size. First, the number of available occurrence records for Circan was limited, particularly in the central and eastern parts of the study area. Although we compiled all available georeferenced records from online databases and published literature, the overall dataset remained relatively small and (more importantly) geographically imbalanced. Such spatial biases are common in occurrence datasets and may violate key assumptions of SDMs, potentially affecting model performance [9]. Small sample sizes also increase the risk of model overfitting and reduce the robustness of predictions. Nevertheless, the use of MaxEnt can be considered a pragmatic approach in situations with limited and biased presence-only data, as it has been shown to perform relatively well under such instances (e.g. [2]).

A further limitation concerns the ecological completeness of the selected predictor variables. Omitting ecologically meaningful variables may result in an incomplete representation of the species’ niche [17]. Circan is known to be disturbance-dependent, yet no predictors directly describing disturbance regimes were included due to a lack of spatially explicit data. Consequently, our models primarily reflect climatic suitability rather than the full set of habitat conditions required by the species. Although ongoing climate change and intensified land-use practices may increase the frequency of disturbed habitats in the future – such as through large-scale forest disturbances that create more open canopies and may facilitate plant invasions (e.g. [63]) – our projections should be interpreted cautiously. Given the current invasion status in Slovenia and Croatia, it appears that Circan has not yet exhibited highly invasive behavior, likely because it depends on specific habitat conditions or the time since introduction has not been long enough to overcome the lag phase. Continued monitoring, particularly in ruderal sites and disturbed forests, will therefore be essential to better understand its future spread.

## Conclusions

Our results demonstrate that climate change is likely to have complex and region-specific effects on the distribution of Circan. Projections suggested a northward shift in suitable areas, with overall net loss. While overall habitat suitability is projected to decline, particularly within the native range, climate change may simultaneously facilitate expansion in parts of the non-native range. In general, under future climate change, habitats will remain most suitable in western and north-western part of the study area. This suggests that global warming and disturbances may facilitate further spread, aligning with trends where climate change elevates naturalization risks for introduced plants in Europe. Management strategies should prioritize monitoring ruderal sites in Slovenia and Croatia to prevent the transition from naturalized populations to invasive ones. At one hand, Circan usually occurs in typical anthropogenic habitats. However, recent findings showed its capacity for colonization of natural habitats, e.g. forest canopy gaps in Dinaric region (personal observation).

The contrasting responses emphasize the importance of integrating multiple environmental predictors and carefully considering model assumptions when forecasting species distributions. By combining climatic, edaphic, and land-cover variables, this study provides a more comprehensive assessment of future range dynamics and offers valuable insights for both methodological development and biodiversity management. Studying range dynamics of invasive plants is important for early and strategic interventions to control and manage their spread.

## Acknowledgements

We thank to all data contributors, who reported occurrence records of *Cirsium candelabrum* in the freely available databases, and to colleagues from Slovenian Forestry Institute who maintain institutional database Sistem Invazivke.

## Declarations

The authors have no relevant financial or non-financial interests to disclose. All authors declare that they have no conflicts of interest.

## Data availability statement

Data used in this study are available for download from Digital repository of Slovenian research organizations (DiRROS), at https://doi.org/10.20315/data1018.

## Supporting Information

**S1 Table. List of environmental variables.** It contains information on 19 bioclimatic (red), 11 soil (blue), 8 land cover (green) data, available from the geodata package (Hijmans et al., 2022). The used databases are WorldClim (Fick and Hijmans, 2017) for bioclimatic variables (download functions “worldclim” for present data and “cmip6” for future scenarios), SoilGrids (Poggio et al., 2021) for soil variables (download function “soil_world”) and ESA WorldCover data set (download function “landcover”) for land cover data.

**S2 Table. Summary statistics.** The values (average, minimum, maximum) were calculated based on 160 occurrence records for 10 environmental variables used in SDM, ranked according to their overall relative importance.

**S3 File. Basic R script for SDM.** The code for constructing a species distribution model in 10 steps, using the biomod2 package and MaxEnt algorithm.

